# Predicting bacterial population crashes during phage therapy

**DOI:** 10.64898/2026.12.03.771180

**Authors:** Jamie Alcira Lopez, Benjamin Raach, Kerwyn Casey Huang, Benjamin H. Good

**Affiliations:** Department of Bioengineering, Stanford University, Stanford, CA 94305, USA; Department of Applied Physics, Stanford University, Stanford, CA 94305, USA; Department of Environmental Microbiology, Swiss Federal Institute of Aquatic Science and Technology, Dübendorf 8600, Switzerland; Institute of Biogeochemistry and Pollutant Dynamics, Department of Environmental Systems Science, ETH Zürich, Zürich 8092, Switzerland; Department of Microbiology and Immunology, Stanford University School of Medicine, Stanford, CA 94305, USA; Chan Zuckerberg Biohub, San Francisco, CA 94158, USA; Department of Biology, Stanford University, Stanford, CA 94305, USA

## Abstract

Bacteriophages, viruses that prey on bacteria, are increasingly being explored as antimicrobial therapeutics, offering a potential solution to rising antimicrobial resistance. However, despite ongoing case studies and clinical trials, predictive frameworks for phage therapy remain limited. Existing models have largely focused on delaying the growth of invading pathogens, but understanding when phage can fully eliminate established bacterial populations remains a critical open challenge. Here, we address this gap by developing a mathematical framework for modeling phage therapy in established, resource-limited populations. We show that therapeutic outcomes are governed by transient population crashes that are exponentially sensitive to the dynamics of resource consumption. We derive analytical approximations that identify the reproductive numbers of phages and bacteria as key predictors of treatment efficacy. Extending this framework to more complex ecological settings, we find that phage-driven crashes create opportunities for resistant strains to expand, while competing microbes can either enhance or inhibit treatment efficacy depending on their effects on pathogen growth and phage replication. Together, our results reveal how ecological context can generate substantial variability in phage therapy outcomes and provide quantitative principles for designing more effective treatments.

## Introduction

Antimicrobial resistance (AMR) is an increasing threat to human health, causing substantial global mortality.^1^ Bacteriophages, viruses that prey on bacteria, are now increasingly being explored as antimicrobial therapeutics to combat drug-resistant infections. Phages often exhibit higher strain specificity than even narrow-spectrum antibiotics,^2^ potentially allowing targeted elimination of otherwise untreatable pathogens while minimizing disruption of beneficial members of the microbiome.^3^ Despite this promise, phage therapy has yet to achieve widespread clinical adoption. Although phages have been deployed under compassionate-use authorizations^4,5^ and multiple clinical trials have been completed or are ongoing,^6,7^ no phage therapeutic has yet received approval from regulatory agencies such as the FDA or PMDA. A significant remaining challenge is the development of predictive quantitative frameworks that can guide phage selection, dosing, and therapeutic design. Given a particular phage, pathogen, and patient, can we predict whether treatment will succeed?

Mechanistic mathematical modeling has become an essential component of modern drug development, with applications ranging from early-stage compound optimization to clinical trial design.^8,9^ For conventional antimicrobials, pharmacological models identify simple quantities that are predictive of efficacy, including drug clearance constants and the fraction of time drug concentrations remain above the pathogen’s minimum inhibitory concentration.^10–12^ Developing analogous predictive principles for phage therapy has proven considerably more difficult. Unlike conventional drugs, phages replicate within their bacterial hosts, causing the therapeutic itself to change in abundance throughout treatment. At the same time, bacterial populations respond through growth, ecological interactions, and evolutionary adaptation. Consequently, even simple predator-prey models can produce rich non-equilibrium dynamics, including rapid population crashes and sustained oscillations.^13–15^ Such crashes have also been observed experimentally during *in vitro* phage treatment.^16^ These dynamics become even more complex when phage therapy is combined with additional treatment modalities, such as antibiotics,^17^ or when pathogens interact with competing members of the resident microbiota.^18^ Because phage amplification depends on bacterial physiology, ecological conditions that alter bacterial growth and competition are also expected to influence therapeutic efficacy.

Despite these challenges, substantial progress has been made in mathematical modeling of phage therapy. Building on decades of ecological theory describing phage–host population dynamics,^19–21^ recent work has begun to inform practical aspects of drug development.^22–29^ For example, models of phage adsorption have clarified appropriate measures of effective phage dose,^30,31^ while other studies have examined the role of factors such as the host immune response.^32^ However, many analytical approaches have focused on the control of acute infections, in which the pathogen population is rapidly expanding but can be cleared by host defenses once pathogen abundance is sufficiently reduced.^33^ For this scenario, elegant analytical expressions have been derived, such as the minimum bacterial density required for phage proliferation, that translate biological parameters into predictions of treatment outcome.^34^ In this acute case, the goal of therapy is control: suppressing the pathogen sufficiently for host defenses to complete clearance. Many applications instead require direct elimination. Chronic infections are a prominent example, in which pathogens are maintained at high, resource-limited densities and are not cleared by host defenses alone. For example, the recent CYPHY clinical trial focused on treatment of persistent *Pseudomonas aeruginosa* infection in cystic fibrosis patients.^7^ Similar demands arise when phages are used to remove pathogens or resistance reservoirs from the gut microbiome.^35^ Previous work has recognized that eliminating bacterial populations poses a fundamentally different challenge from controlling acute infections,^33^ yet analytical frameworks for predicting when such elimination is possible remain limited.

In this work, we develop an analytical framework for predicting whether phages can eliminate an established, resource-limited bacterial population. We couple a standard model of phage infection to resource-explicit bacterial growth, allowing ecological conditions to directly influence treatment dynamics. We show that therapy efficacy is controlled primarily by the rapid population crash that occurs shortly after phage administration, which can drive pathogen elimination even when the long-term post-treatment equilibrium predicts persistence. We derive analytical approximations for the magnitude of this crash and identify the bacterial and phage reproductive numbers as the key quantities controlling treatment outcome. We then demonstrate that the same framework extends naturally to resistance evolution, microbial competition, and fluctuating environments, revealing how ecological context reshapes phage therapy dynamics and suggesting general principles for the rational design of phage therapies.

## Results

### A model of phage therapy incorporating bacterial resource competition

We begin with a simple ecological model of phage-bacteria interactions (**Fig. 1a**) in which bacterial growth is explicitly limited by consumption of abiotic resources and phages replicate by lysing bacteria. To isolate the core ecological mechanisms governing treatment dynamics, we initially consider a single nutrient resource, a single phage-sensitive bacterial strain, and a single phage strain growing in a chemostat-like environment. More complex ecological settings and evolutionary processes, including resistance, are introduced in later sections.

**Figure 1:**
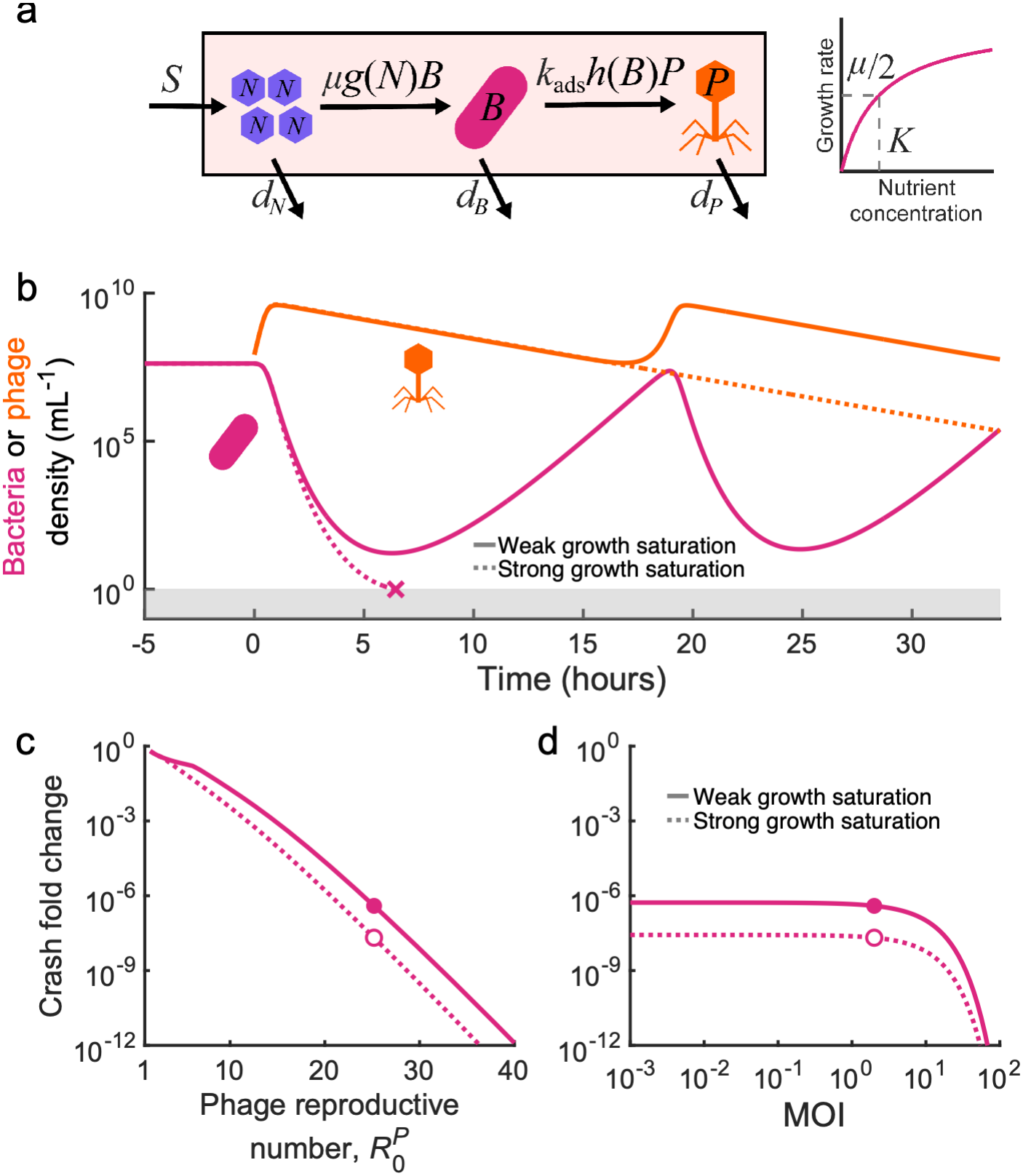
Phage therapy exhibits transient population crashes that are highly sensitive to ecological parameters. (a) Schematic of the single-bacterium, single-phage model. Nutrients are consumed by bacteria, which are subsequently lysed by phages, generating new phage particles. Bacterial growth is governed by a Monod function with half-saturation constant *K*. (b) Comparison of the transient response to phage treatment in equivalent bacterial populations with weakly or strongly saturated growth functions. To vary the degree of growth saturation at the phage-free steady state, we vary the values of *d*_*N*_, *d*_*B*_, and *S*. The weakly saturated case corresponds to *S* = 30 mg/(L · h) and multiplicity of infection (MOI) = 2 with otherwise baseline parameters, while the strongly saturated case corresponds to the same conditions but with *d*_*N*_, *d*_*B*_, and *S* multiplied by 2.2. (c) Variation of the minimum bacterial density relative to its pre-treatment value (crash fold change) with phage reproductive number, 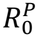, for the weakly and strongly saturated cases. Circle markers indicate the parameter values used in panel b. (d) Variation of crash fold change with MOI for the weakly and strongly saturated cases. Circle markers indicate the parameter values used in panel b. Simulation parameters are provided in **Methods**.

Our framework builds on existing models of phage therapy,^32^ but differs in one crucial respect. Rather than describing bacterial growth phenomenologically, for example through logistic growth, we explicitly model growth through competition for resources. Resource-competition models have been shown to accurately capture microbial community dynamics across diverse environments.^36,37^ As we show below, this seemingly modest change fundamentally alters the transient dynamics that govern phage therapy.

Let *N* denote the nutrient concentration, *B* the bacterial density, and *P* the phage density. Nutrients enter the system at rate *S* and are removed with first-order rate constant *d*_*N*_. Bacteria consume nutrients at rate *µg*(*N*)*B*, where *µ* is the maximum nutrient uptake rate and *g*(*N*) is the bacterial growth function. Nutrient uptake is converted into bacterial biomass with yield *Y*, while bacteria are removed with per-capita rate constant *d*_*B*_, representing processes such as host immune clearance. Phages infect and lyse bacteria at rate *k*_ads_*h*(*B*)*P*, where *k*_ads_ is the adsorption constant (here assumed to be equivalent to infectivity), and *h*(*B*) is a lysis function that captures the density dependence of infection. Each successful infection produces a burst of *β* new phage particles, and phages are removed with per-capita rate constant *d*_*P*_. The phage removal rate *d*_*P*_ is analogous to the drug elimination rate that plays a central role in conventional pharmacology. Together, these processes yield the coupled ordinary differential equations

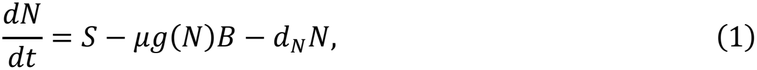

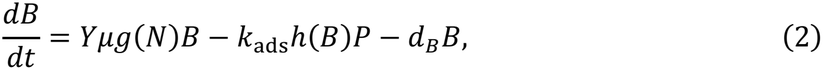

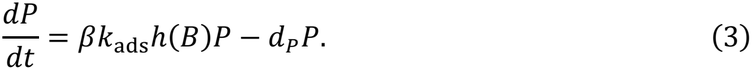

When introducing phage into an established bacterial population, we define the multiplicity of infection (MOI) as the ratio of the initial phage and bacterial densities, MOI 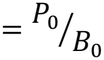. This represents the input MOI rather than the number of successful infections per bacterium, which also depends on phage adsorption and other ecological factors.^38^

For bacterial growth, we primarily consider Monod kinetics,

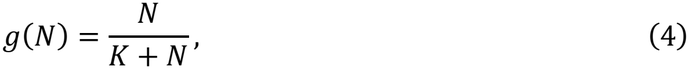

where *K* is the half-saturation constant. When nutrient concentrations are low (*N* ≪ *K*), bacterial growth increases approximately linearly with nutrient concentration, whereas for *N* ≫ *K*, growth is saturated and becomes largely insensitive to additional nutrient availability. Although real bacterial growth can involve additional complexities, including multiple limiting nutrients or cooperative uptake, Monod kinetics provide a minimal and broadly applicable description of nutrient-limited growth. We assume mass-action infection kinetics for our analyses, with *h*(*B*) = *B*. For illustration purposes, we focus on parameter values representative of *Escherichia coli* and well-characterized lytic phages (**Methods**), although our results do not depend on a particular parameterization.

Two key dimensionless quantities emerge naturally from this model: the phage reproductive number, 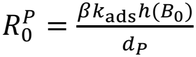, and the bacterial reproductive number, 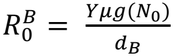, where *B*_0_ represents the steady-state bacterial density in the absence of phage, and *N*_0_ represents the steady-state nutrient concentration in the absence of bacteria. Thus, 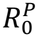 describes the capacity of phages to proliferate when introduced into an established bacterial population, whereas 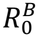 describes the capacity of bacteria to proliferate when introduced into a bacteria-free environment. More generally, a reproductive number measures the net number of offspring produced by an individual introduced into a naïve environment, or equivalently, its invasion fitness at low population density. Note that 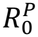 is closely related to the proliferation threshold developed by Payne and Jansen.^34^ As we show throughout the remainder of the manuscript, these two reproductive numbers provide a compact description of phage therapy dynamics and largely determine the magnitude of the transient bacterial crash following phage administration.

### Phage-driven bacterial population crashes are highly sensitive to the dynamics of resource consumption

We first examined how ecological growth conditions shape the response of an established bacterial population to phage treatment. We focus on the regime of active phage replication (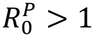; the simpler, antibiotic-like dynamics observed when 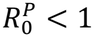 are described in **Methods**). Although both the bacterial and phage populations often approach steady states, this equilibrium fails to capture the dynamics most relevant to therapeutic success. Rather than approaching equilibrium monotonically, the bacterial population undergoes a pronounced transient decline that can fall far below its eventual steady-state abundance before recovering (**Fig. 1b**). We refer to this transient minimum as a phage-driven crash. Under strongly saturated growth kinetics, an initial population of ~10^7^ cells/mL falls below the extinction threshold of a single cell in the modeled 1-mL volume (**Fig. 1b,c**). Such transient crashes are likely more relevant to therapeutic outcome than the eventual equilibrium, since a sufficiently deep crash could eliminate the infection outright. Moreover, because phage resistance can emerge rapidly,^4,5^ the population may never reach the predicted long-term equilibrium, further emphasizing the importance of transient dynamics.

We quantify treatment efficacy using the crash magnitude, *B*_min_/*B*_0_, defined as the minimum bacterial density relative to its pre-treatment abundance. If efficacy were determined solely by the post-treatment equilibrium, one would predict relatively weak dependence on ecological conditions. In our model, the equilibrium bacterial density after phage invasion is 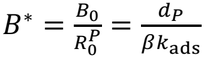, which depends inversely on the phage adsorption constant and burst size, proportionally on phage clearance, and is independent of bacterial growth kinetics.

The transient crash exhibits dramatically different behavior. Weakly and strongly saturated growth regimes have identical phage reproductive numbers, 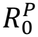, yet the strongly saturated system undergoes a substantially deeper crash that reaches extinction (**Fig. 1b**). Thus, resource uptake dynamics, which do not influence the post-treatment equilibrium, fundamentally determine the potential for phage-mediated bacterial elimination.

This sensitivity is not limited to growth kinetics. Although the crash magnitude initially scales approximately with 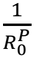, it rapidly transitions to an exponential dependence, with a twofold increase in 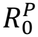 producing up to seven additional orders of magnitude of bacterial reduction (**Fig. 1c**). The crash magnitude also depends nonlinearly on MOI (**Fig. 1d**). Below a threshold, increasing MOI has little effect, whereas above this threshold relatively small increases in phage dose dramatically deepen the crash.

Together, these results suggest that the potential for pathogen elimination depends primarily on transient non-equilibrium crash dynamics rather than long-term steady-state behavior. Because crash magnitude can depend exponentially on phage reproductive parameters, modest differences in pathogen physiology or infection-site ecology may translate into large differences in therapeutic efficacy.

### A two-phase framework for phage-driven crashes

To understand why crash magnitude depends so strongly on ecological conditions, we sought an analytical description of the transient dynamics. Throughout this section, we focus on the first crash, which we later show is the only crash likely to occur before resistance emerges. Previous work on the classical susceptible-infected-recovered (SIR) model showed that epidemic crashes scale as 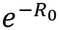^14,15^ While this captures the exponential dependence on 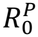 observed in our model, it cannot explain the additional ecological dependencies that emerge from the dynamics of resource competition.

Although the full dynamical system (Eqs. 1-3) cannot be solved exactly, inspection of the trajectories reveals that the crash unfolds in two distinct phases, each governed by a simplified and analytically tractable set of equations (**Fig. 2a, Methods**). Phase I, which we refer to as the lysis phase, is characterized by rapid phage amplification and bacterial lysis. During this phase, bacterial growth plays little role, and the rate of population decline is determined primarily by 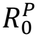. Once the bacterial population has been sufficiently depleted, the system enters phase II, the rebound phase. Here, phage replication becomes negligible relative to phage removal, while nutrient accumulation caused by the crash increases the potential for bacterial regrowth. Initially, bacterial density continues to decline because of the large phage population generated in phase I. However, increasing nutrient availability accelerates bacterial growth, with the maximum net growth rate set by 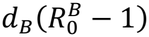. Concurrently, phage abundance decreases through dilution, progressively weakening lysis. The crash reaches its minimum when bacterial growth balances phage-mediated death, after which the population recovers provided extinction has not occurred.

**Figure 2:**
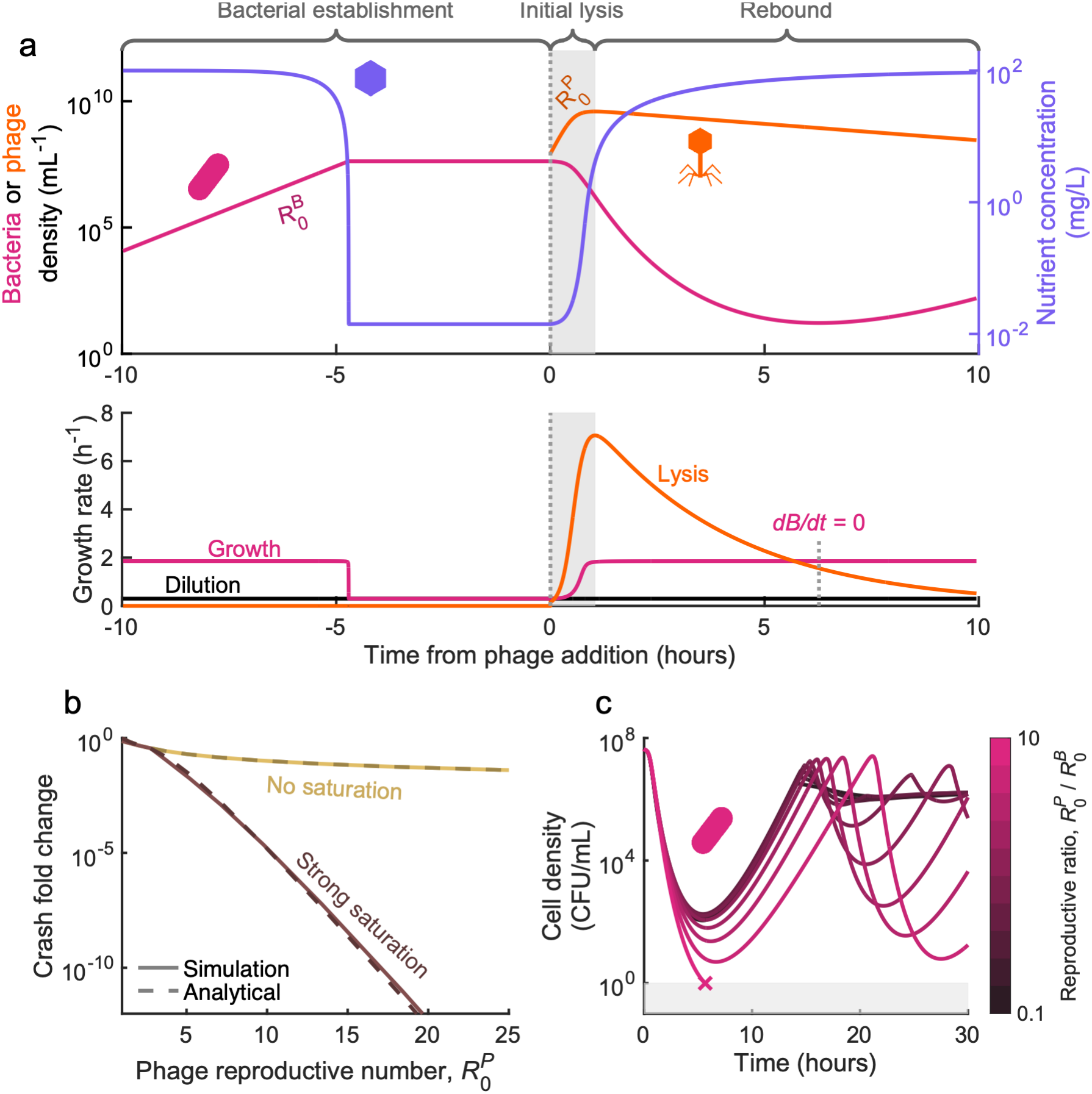
Phage-driven bacterial crashes can be approximated as a two-phase process. (a) Schematic of the stages of bacterial establishment and phage treatment, with the corresponding rates of bacterial growth, dilution, and phage-mediated lysis shown below. Before phage addition, the pathogen population establishes a steady state, with its initial growth rate determined by 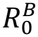 and subsequently declining to match dilution as nutrients are depleted. Upon phage addition, there is an initial rapid lysis phase in which phages amplify at a rate determined by 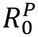, followed by a rebound phase in which the bacterial population continues to decline until increasing bacterial growth balances phage-mediated lysis and dilution. (b) Comparison of analytical two-phase approximations and numerically simulated crash fold changes. “No saturation” corresponds to a linear growth function, *g*(*N*) = *N*/*K*, while “Strong saturation” corresponds to a nearly constant growth function (Monod growth with *K* = 10^−5^ mg/L). Simulations sweep across nutrient supply values, *S* = 0.3 to 120 mg/(L · h), with *d*_*B*_ = 0.66 h^−1^, *d*_*N*_ = 0, MOI = 100, and *k*_ads_ = 1.8 × 10^−9^ (no saturation) or 9.0 × 10^−9^ mL/ (CFU · h) (strong saturation). (c) Post-treatment bacterial trajectories as a function of the reproductive ratio 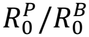, with lighter colors indicating larger ratios. The reproductive ratio is modulated by varying *d*_*N*_, *d*_*B*_, and *S* while maintaining the same starting pathogen population. Model parameters in panels a-c are the same as in **Fig. 1b** unless otherwise specified.

This two-phase decomposition enables analytical approximations of the crash magnitude across a broad range of growth functions and parameter regimes (**Methods**). For example, for strongly saturated growth and in the limit where phage lysis greatly exceeds maximum bacterial growth 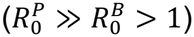, the magnitude of the crash is well-approximated by

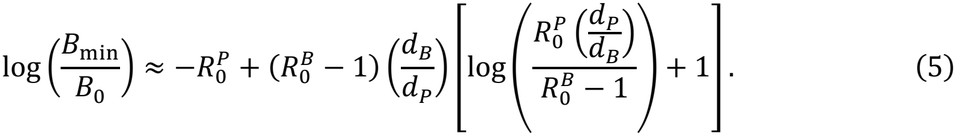

Rather than depending independently on the many parameters of the model, this approximation shows that the crash magnitude is governed primarily by the phage and bacterial reproductive numbers. The two terms in Eq. 5 have straightforward mechanistic interpretations. The first term recovers the classical SIR scaling^14,15^ and reflects bacterial elimination due to lysis, producing the exponential dependence on 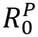. The second arises from bacterial regrowth during the rebound phase and introduces a new dependence on 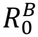. Thus, the two reproductive numbers capture the competing processes of bacterial elimination and recovery that together determine therapeutic efficacy.

Related expressions accurately reproduce numerical simulations across a wide range of ecosystems with both unsaturated and strongly saturated growth kinetics (**Fig. 2b**), validating the two-phase decomposition. Indeed, across the parameter regimes examined, crash magnitude was strongly associated with the ratio of 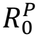 and 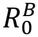, which we term the ‘reproductive ratio’ (**Fig. 2c**). This indicates that these two variables capture the dominant ecological determinants of the transient response.

Beyond providing quantitative predictions, the two-phase framework explains the remarkable parameter sensitivity observed in our model (**Fig. 1b-d**). The exponential dependence on 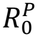 follows directly from the lysis phase: increasing phage infectivity (*k*_ads_), burst size (*β*), or initial bacterial density (*B*_0_), or decreasing the phage removal rate (*d*_*P*_) all increase 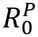, accelerating bacterial elimination throughout the crash and producing an exponential increase in crash magnitude. The dependence on MOI also follows naturally from phase I. When MOI ≪ 1, the initial phage population is too small to appreciably affect bacterial abundance and must first amplify before widespread lysis begins. Consequently, changing the initial phage dose primarily alters the duration of the lysis phase, shifting the timing of the crash while having relatively little effect on its magnitude. Indeed, doubling the initial phage dose advances the crash by approximately one phage population doubling time. In contrast, when MOI ≫ 1, the large initial phage population immediately suppresses bacterial growth, shortening the lysis phase and substantially deepening the crash.

The framework similarly explains the sensitivity to bacterial growth kinetics observed in **Fig. 1**. Because bacterial decline is exponential, relatively small changes in the timing of recovery produce disproportionately large differences in crash magnitude. When bacterial growth is initially far from saturation, nutrient accumulation during the lysis and rebound phases substantially accelerates growth, allowing the population to recover and limiting the crash. Under strongly saturated growth, however, increasing nutrient concentrations have little effect on bacterial growth rate. Recovery is therefore delayed until phage abundance has declined sufficiently through dilution, prolonging the rebound phase and dramatically amplifying the crash.

In summary, these results show that the transient dynamics of phage therapy can be understood through a simple two-phase picture governed primarily by the phage and bacterial reproductive numbers. We next leverage this framework to examine how these dynamics change in more complex ecological and evolutionary settings.

### Phage-driven crashes promote resistance expansion

In clinical settings, pathogen populations frequently develop resistance to therapeutic phages through either *de novo* mutation or expansion of pre-existing resistant strains.^4,5^ Because the selective advantage of resistance during phage treatment can be substantial, resistant populations can emerge on timescales comparable to the transient crashes described above. We therefore extended our model to include a resistant strain with density *B*_*r*_ that competes for the same limiting resource but differs from the sensitive strain in both growth rate and phage susceptibility. Relative changes in growth and infectivity are parameterized by the fitness effect *s* and the infectivity reduction *f*_*r*_, respectively, giving

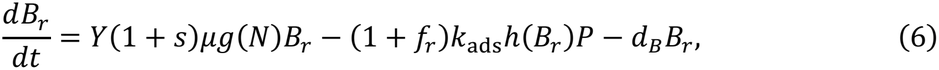

with the corresponding modifications to the nutrient and phage dynamics (**Methods**).

We first examined how resistance alters the transient dynamics of the sensitive population. **Fig. 3b,c** shows representative trajectories for a fully resistant mutant (*f*_*r*_ = −1) with a small fitness cost (*s* = −0.01). When resistance arises from an early *de novo* mutation, which we approximate by introducing a single resistant cell at the time of phage administration (**Fig. 3b**), the sensitive population follows nearly the same trajectory as in the absence of resistance until reaching essentially the same crash minimum. Likewise, the resistant population exhibits little expansion during the early stages of treatment and exceeds the sensitive population only near the crash point.

**Figure 3:**
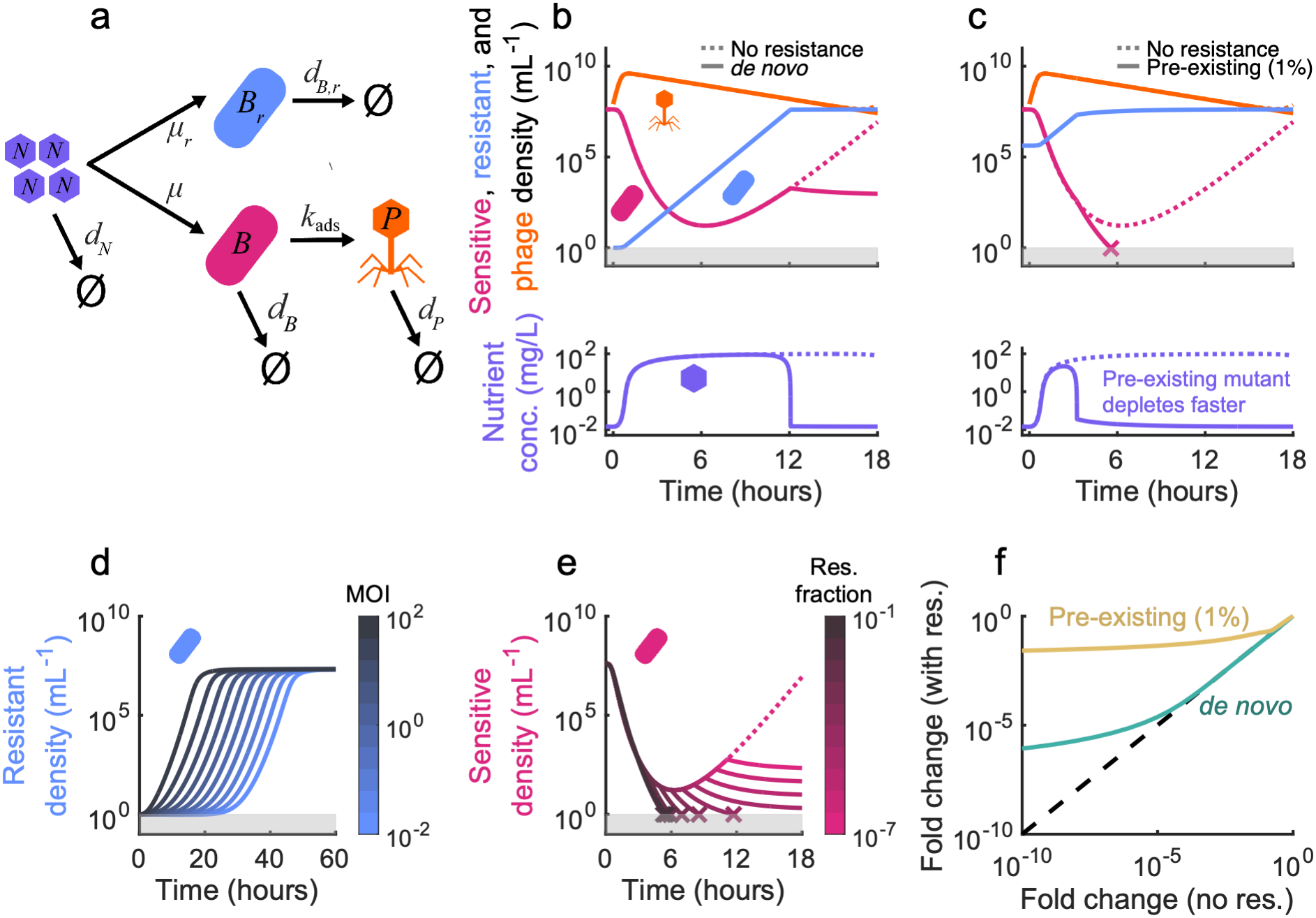
Expansion of phage-resistant strains is coupled to the crash of the sensitive population. (a) Schematic of the model incorporating a phage-resistant strain that competes with the sensitive strain for nutrients but is not susceptible to phage infection. (b,c) Simulated phage treatment with a resistant population introduced as a single cell at the time of phage addition to approximate *de novo* phage resistance (b), or present at an initial frequency of 1% (c). Solid lines indicate simulations with resistance, while dotted lines indicate the corresponding simulations without resistance. Parameters are the same as in the weak saturation case in **Fig. 1b**, with *s* = −0.01 and *f*_*r*_ = −1. (d) Effect of initial phage MOI on the expansion of resistant bacteria arising *de novo*. Parameters are the same as in the weak saturation case in **Fig. 1b** except that *k*_ads_ = 1.8 × 10^−10^ mL/(CFU · h), *d*_*P*_ = 0.03 h^−1^, and *S* = 15 mg/(L · h). (e) Effect of initial resistant-strain frequency on the post-treatment trajectories of the sensitive population. Crosses mark the point where sensitive bacteria reach extinction. Parameters are the same as in panels b and c. (f) Overall efficacy of bacterial elimination in the presence of *de novo* or 1% pre-existing resistance across values of 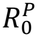. Crash fold change is calculated from the minimum combined density of sensitive and resistant bacteria relative to the initial total bacterial density. The dashed line indicates equal fold changes with and without resistance. Parameters are the same as in panels b and c.

The two-phase framework provides a simple explanation for this temporal ordering. During the lysis phase, the resistant population remains too small to substantially influence the sensitive strain. As the crash progresses, however, conditions become increasingly favorable for resistant expansion. As the sensitive population declines, nutrient consumption decreases and resource availability increases. Because resistant cells are not limited by phage predation, they capture these newly available nutrients and expand, while the sensitive population remains suppressed by phage. Thus, rather than preventing the crash, resistance expansion is accelerated by the ecological conditions created by the crash. This ordering persists even when resistance is already present before treatment. **Fig. 3c** shows a population in which resistant cells comprise 1% of the pathogen prior to phage administration. Although the trajectories diverge earlier, the sensitive population still undergoes a pronounced crash, and the resistant strain reaches high abundance only after phages have substantially depleted the susceptible population.

The temporal separation between the initial crash and substantial resistance expansion simplifies prediction of treatment dynamics. Because the resistant population has little influence on the initial crash, the trajectory of the sensitive strain can be accurately approximated by the non-evolutionary framework developed above (**Fig. 2**). Conversely, because the crash creates conditions that accelerate resistant expansion, the timing of resistant expansion can also be predicted using the same framework. For example, when MOI ≪ 1, each doubling of the initial phage dose advances the time required for the resistant population to reach a given frequency by approximately one phage population doubling time (**Fig. 3d**). This follows directly from the dependence of crash timing on MOI described above, together with the additional bacterial generations required for the resistant strain to expand once the crash begins.

Although resistance has relatively little influence on the initial crash, it strongly affects the long-term composition of the pathogen population. Indeed, once the resistant strain expands sufficiently, it suppresses the recovery of the sensitive strain, preventing the repeated crashes seen in monoculture. This distinction is particularly relevant to therapeutic strategies that exploit evolutionary trade-offs between phage resistance and antibiotic susceptibility.^17^ Consistent with previous theory, phage predation creates a second ecological niche that can permit long-term coexistence between sensitive and resistant strains that would otherwise competitively exclude one another.^39^ However, as with the sensitive-only model, transient dynamics can alter this outcome. While the deterministic, continuous-population model predicts that all parameter sets in **Fig. 3** eventually converge to sensitive-resistant coexistence, sufficiently large pre-existing resistant populations deepen the crash and can drive the sensitive strain below the extinction threshold (**Fig. 3e**).

Finally, we examined how resistance influences overall treatment efficacy. Although resistant populations can accelerate extinction of the sensitive strain, they reduce the overall crash experienced by the total pathogen population. The achievable log reduction is bounded by the initial abundance of resistant bacteria (**Fig. 3f**), since phage cannot eliminate cells that they cannot infect. Consequently, pre-existing resistance places a ceiling on therapeutic efficacy. When resistance must arise *de novo*, however, reducing pathogen biomass before treatment could lower the supply of resistance mutations and thereby improve the probability of complete clearance, even if the resulting decrease in 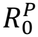 weakens phage amplification.

### Community context has a variable impact on phage efficacy

Pathogens often do not exist in isolation, instead occupying complex microbial communities. These neighboring microbes may represent members of the resident microbiota, co-infecting pathogens, or intentionally introduced competitors designed to suppress pathogen growth.^18^ Such competitors are increasingly relevant both because resident microbes contribute to colonization resistance against pathogens^40^ and because microbial therapeutics, including fecal microbiota transplantation,^41^ have emerged as complementary approaches to antimicrobial treatment. Despite this growing interest, it remains unclear what impact microbial competitors have on phage therapy.

To investigate this question, we extended our resource-competition model to include a phage-insensitive competitor species and three nutrient resources (**Fig. 4a**). One nutrient is consumed exclusively by the pathogen, one exclusively by the competitor, and one is shared between both species, reflecting the partitioning of private and shared ecological niches observed in gut microbial communities.^36^ The pathogen, with density *B*_1_, is susceptible to phage, whereas the competitor, with density *B*_2_, is completely resistant. The resulting bacterial dynamics are:

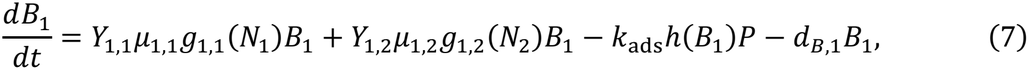

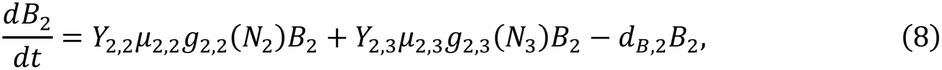

with the corresponding nutrient dynamics given in **Methods**. Here, the subscripts *i, j* denote the parameters describing microbe *i*’s utilization of nutrient *j*.

**Figure 4:**
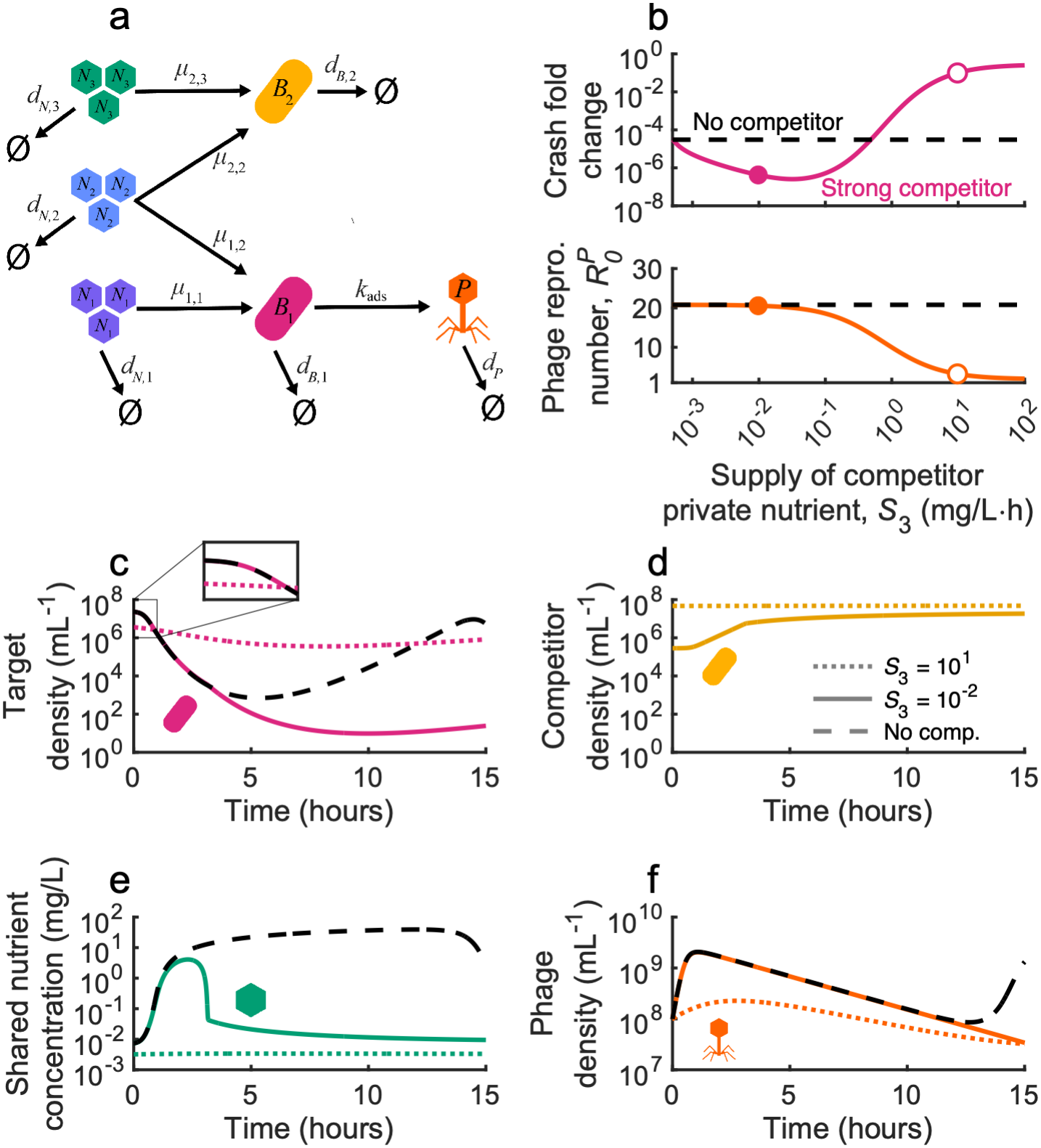
Microbial competition can either enhance or suppress phage therapy efficacy. (a) Schematic of the community model, consisting of a phage-sensitive pathogen, a phage-insensitive competitor, and three nutrients. The pathogen and competitor each consume a private nutrient (*N*_1_ and *N*_3_, respectively) and compete for a shared nutrient (*N*_2_). (b) Dependence of pathogen crash fold change (top) and phage reproductive number, 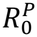 (bottom), on the supply rate of the competitor’s private nutrient, *S*_3_. Black dashed lines indicate the corresponding values in the absence of a competitor. Filled and open circles indicate the intermediate- and strong-competition conditions examined in panels c-f, respectively. (c-f) Simulated trajectories of pathogen density (c), competitor density (d), shared nutrient concentration (e), and phage density (f) under varying levels of competition. In this simulation, the shared niche is large relative to the pathogen’s private niche and both pathogen and competitor have a higher maximum growth rate on the shared nutrient than on their respective private nutrients. Detailed simulation parameters are provided in **Methods**.

We varied the steady-state abundance of the competitor by changing the supply rate of its private nutrient, *S*_3_, and quantified the resulting pathogen crash following phage administration. Surprisingly, competitor abundance has a non-monotonic effect on therapy efficacy (**Fig. 4b**). At low density, the competitor has little influence on the crash.

At intermediate density, the crash becomes substantially deeper, enhancing phage efficacy. However, further increases in competitor abundance reverse this trend, and sufficiently large competitor populations can prevent a pronounced phage-driven crash altogether.

The two-reproductive-number framework provides a simple explanation for this behavior. Competitors influence therapy through two opposing mechanisms. Before phage treatment, they suppress pathogen abundance through resource competition, reducing the phage reproductive number 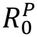. During treatment, however, competitors also consume the nutrient buildup that results from the pathogen crash, limiting bacterial recovery in a manner analogous to reducing the bacterial reproductive number 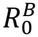. These two phenomena have opposite effects on therapy efficacy, and their relative strengths are determined by competitor abundance.

When competitor abundance is low, neither mechanism is substantial. Pathogen density before treatment remains largely unchanged, leaving 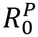 nearly constant (**Fig. 4b**), while the competitor expands too slowly during the crash to significantly inhibit nutrient accumulation or bacterial recovery (**Fig. 4c-e**). Consequently, therapy closely resembles the single-species case. At intermediate abundance, however, the competitor still has little effect on pathogen density prior to treatment and therefore minimally alters 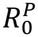. In contrast, it expands rapidly during the crash, consuming nutrients that would otherwise drive pathogen rebound and thereby suppressing the pathogen’s effective growth potential (lower 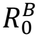). The resulting reduction in bacterial recovery substantially deepens the crash despite only minor changes in phage dynamics (**Fig. 4f**). When competitor abundance becomes sufficiently high, suppression of the pathogen before treatment dominates. The resulting decrease in pathogen density substantially lowers 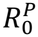 (**Fig. 4b,c**), reducing phage amplification and overwhelming the beneficial suppression of pathogen recovery. Consequently, therapy efficacy declines.

These results identify a simple ecological design principle for combining phage with competitor microbes. Competitors may be most effective when initially present at sufficiently low density to avoid substantially reducing pathogen abundance before treatment, but capable of rapidly expanding during the pathogen crash to suppress bacterial recovery. More broadly, this behavior illustrates how seemingly complex community interactions can be understood through their opposing effects on phage amplification and bacterial recovery, reinforcing the utility of the two-reproductive-number framework for understanding phage therapy efficacy.

### Nutrient depletion can protect bacteria from phage-mediated elimination

We have thus far considered phage therapy in environments with continuous nutrient supply, but real ecosystems are subject to fluctuations, such as the periodic supply of nutrients to the gut microbiome.^42^ Nutrient fluctuations may be particularly relevant for phage therapy given the sensitivity to resource competition dynamics we have identified. To analyze how such fluctuations impact phage therapy, we consider a single batch growth model in which a bolus of nutrients is added at the start of the batch (**Fig. 5a**). Batch cultures are widely used experimentally and provide a simple setting for examining the consequences of nutrient depletion.^37^ The equations governing this model are similar to those of the chemostat model, except with all dilution terms set to zero (**Methods**). Each individual batch begins with a bolus of nutrients, *N*_*B*_, which microbes consume for a set time, *t*_*f*_. Unlike in the chemostat model, the nutrient level in a batch may fall to near zero, a state in which microbial growth is minimal and productive phage infection may be strongly inhibited.^43–46^ To account for this, we modify the model to include growth-dependent lysis, where the lysis rate is now a saturating function of the pathogen growth rate, 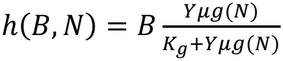 (**Fig. 5a**), with *K*_*g*_ setting the growth-rate scale for lysis saturation.

**Figure 5:**
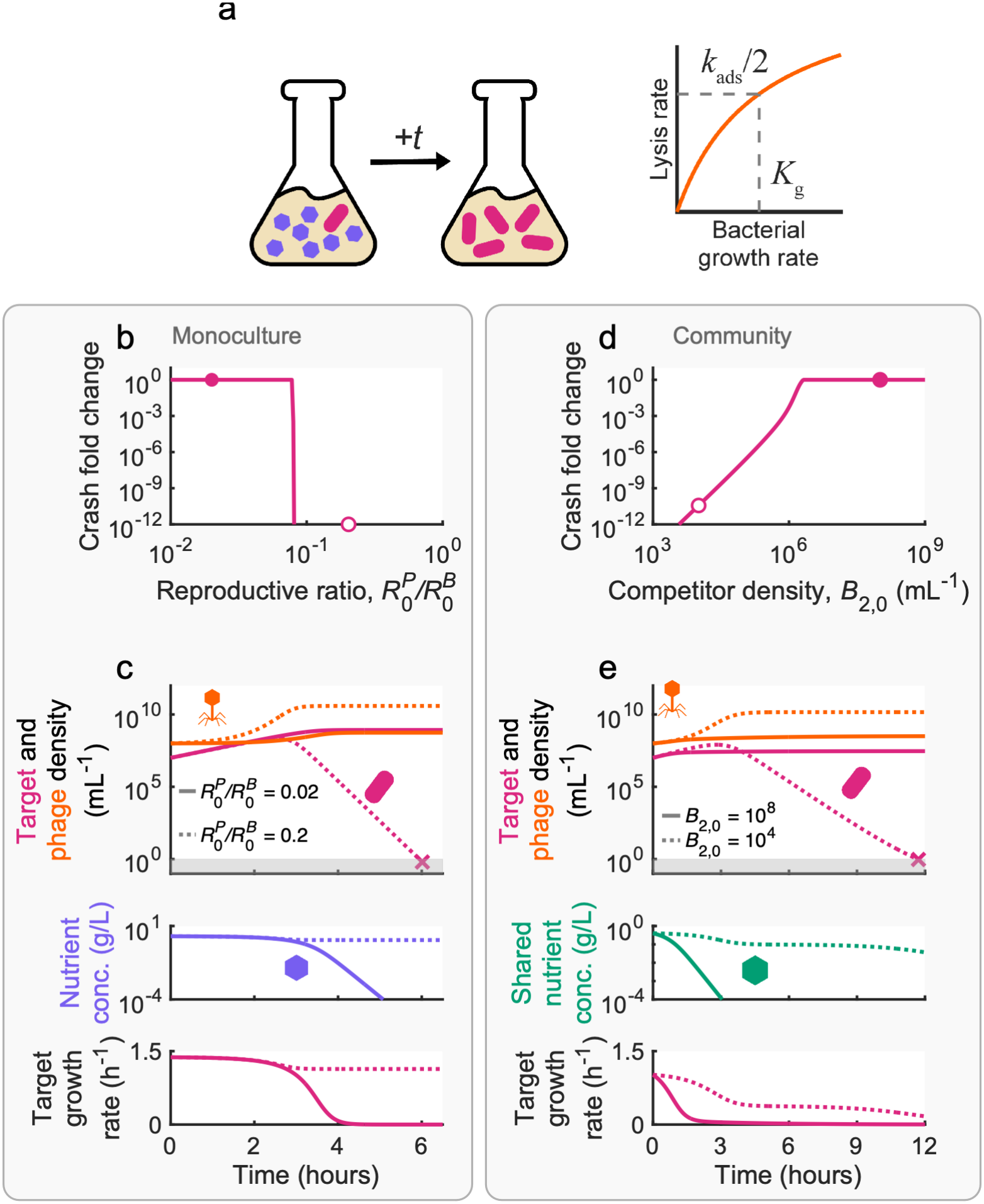
Phage therapy efficacy is modulated by batch growth and nutrient availability. (a) Schematic of the batch growth model, in which a bolus of nutrient is added and growth is allowed to proceed without continuous nutrient supply or dilution. In this model, the phage-mediated lysis rate is modulated by the bacterial growth rate, approaching zero as bacterial growth ceases. (b) Crash fold change as a function of the initial batch reproductive ratio 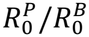 in a monoculture model with *N*_*B*_ = 2 g/L, *K* = 0.7 g/L, and *K*_*g*_ = 0.5 h^−1^. The reproductive ratio is modulated by varying *k*_ads_. Other parameters are given in **Methods**. (c) Time courses of bacterial and phage densities, nutrient concentration, and bacterial growth rate corresponding to the filled and open circular markers in panel b. At low reproductive ratios, bacterial growth depletes the available nutrient before phages can substantially reduce the bacterial population, whereas higher ratios permit continued phage-mediated killing. (d) Crash fold change as a function of initial competitor density in a two-species, three-nutrient model. Here, [*N*_*B*,1_, *N*_*B*,2_, *N*_*B*,3_] = [0.02, 0.4, 0.06] g/L, *K* = 0.4 g/L, *k*_ads_ = 4.5 × 10^−10^ mL/(CFU · h), 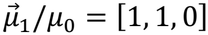, and 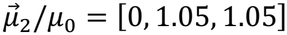. All other parameters are the same as in panel b. (e) Time courses of bacterial and phage densities, shared nutrient concentration, and pathogen growth rate corresponding to the filled and open circular markers in panel d. Higher initial competitor density accelerates depletion of the shared nutrient, reducing pathogen growth and consequently suppressing phage-mediated lysis.

We first examine how the balance between phage replication and bacterial growth, quantified by a batch-specific analogue of the reproductive ratio, 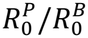 (**Methods**), influences phage therapy outcome in monoculture, analogous to **Fig. 2c**. At low reproductive ratios, the phage has minimal effect and does not reduce the population below its initial abundance (**Fig. 5b**). This occurs despite the absence of phage dilution, which allows phages to persist even when bacterial killing has effectively ceased. However, once a threshold is crossed, treatment efficacy increases sharply, producing much larger crash fold changes. This drastic shift in efficacy is driven by the resource dynamics. When the reproductive ratio is low, lysis is slow relative to bacterial growth, and the bacteria can deplete the nutrient level to near zero. In this low-nutrient state, microbial growth and phage lysis become negligible, preventing a crash (**Fig. 5c**). Thus, phage therapy can fail despite the continued presence of abundant phages. The dynamics change at higher reproductive ratios: once phage lysis becomes rapid enough, bacterial growth is no longer sufficient to completely deplete the nutrients and halt lysis. In this case, the remaining bacterial population persists in a resource-rich environment, enabling the phage to continue lysing the bacterial population for the rest of the batch (**Fig. 5c**). Thus, the large variations in bacterial growth rate that occur during batch growth substantially alter the relationship between the reproductive ratio and the crash fold change. However, the general principles derived from the chemostat case still apply: the balance between phage amplification and bacterial growth remains central to treatment outcome, and resource availability determines whether phage-mediated killing can continue.

We next explore the multispecies case in a single batch growth context. Analogous to **Fig. 4**, we consider a three-nutrient model with strong competition for a large, shared niche and vary the initial competitor abundance at the start of the batch. In this case, addition of the competitor strain has a negative impact on therapy efficacy, with large competitor populations corresponding to less severe crashes (**Fig. 5d**). Similar to the monoculture batch growth case, this behavior is driven by nutrient depletion (**Fig. 5e**). If there is only a small competitor population, the initially high shared nutrient concentration is not reduced sufficiently to halt phage activity, leading to an extended period of lysis. However, a large competitor population can rapidly draw down the shared nutrient and halt bacterial growth, thereby suppressing growth-dependent phage lysis and preventing a crash from occurring. As in the chemostat case, the addition of a competitor can counterintuitively benefit the target pathogen. Unlike in the chemostat model, however, competition protects the pathogen by limiting the nutrient availability required for productive phage infection, rather than by altering the balance between phage amplification and bacterial recovery.

## Discussion

Our framework extends existing theory of phage therapy from control to elimination of established bacterial populations, as required in chronic infections or microbiome editing. We find that phage treatments of such populations exhibit bacterial population crashes that can deviate far from the long-term steady state, potentially driving the pathogen to extinction or reducing its abundance to levels at which immune control is possible.^32^ Moreover, the magnitude of these crashes can be exponentially sensitive to ecological context, including both phage and bacterial growth parameters. We show that much of this sensitivity can be understood through the balance between phage amplification and bacterial recovery, which is captured by the reproductive ratio 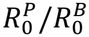, the ratio of the phage and bacterial reproductive numbers. This quantity is closely related to the predictive quantities derived for acute infections,^34^ providing a connection between models of acute infection control and elimination of established populations. The importance of the reproductive ratio indicates that, in addition to the properties of the phage itself, the dynamics of bacterial growth are a key factor in determining efficacy, mirroring the dependence of some antibiotics on sufficient bacterial growth. The principles underlying this framework, while initially derived from a single-phage and single-species context, also help explain treatment outcomes in more complex models incorporating resistance, competitor bacteria, and batch growth.

These results have implications for the design of phage therapy pharmacokinetic experiments. In traditional pharmacokinetic experiment design, emphasis is placed on measuring quantities that represent overall drug exposure, such as the area under the time-concentration curve and the maximum drug concentration reached. These measurements are often initially performed in healthy subjects, as has been done in existing phage pharmacokinetics studies.^29,47^ This emphasis on exposure arises from the predictions of traditional pharmacological models, in which efficacy is often linked to overall exposure. However, phage exposure alone is insufficient to predict efficacy in our model; we show cases in which phages remain at high density (>10^8^ PFU/mL) throughout treatment yet fail to produce a crash (**Fig. 5c**,**e**). Furthermore, phage exposure in uninfected hosts will likely not predict phage exposure in infected hosts except in the passive phage therapy regime (**Methods**), though such data can be used to infer phage clearance. Instead, our analysis indicates that the key predictors of efficacy are the phage and pathogen reproductive numbers. The log-slope of initial phage expansion is 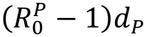 and therefore provides a means of estimating 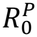 when combined with measurements of phage clearance. Based on this, we suggest that both *in vitro* and *in vivo* phage therapy studies should devote substantial sampling effort to the early stages of treatment, when phage amplification can be quantified. By contrast, the pathogen reproductive number is generally not accessible from a drug-concentration curve and instead requires measurements of pathogen growth and its ecological conditions. While such measurements may not be feasible on a per-patient basis, it may be informative to characterize bacterial growth potential across different infection environments. We predict that infections characterized by lower 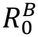 may be more susceptible to phage-mediated elimination, provided phage amplification remains sufficient. In sum, our work suggests that prediction of phage therapy requires a different set of experimental metrics from those typically emphasized in traditional pharmacology.

Our framework predicts that combination phage-antibiotic therapies can be effective, particularly those which exploit trade-offs associated with phage resistance evolution.^17^ As expected, we find that phage therapy cannot entirely eliminate the pathogen population if resistant cells persist and expand. However, we do show that the sensitive strain of the pathogen can be eliminated. Thus, treatment approaches that deploy antibiotics targeting the drug vulnerabilities associated with phage resistance emergence may improve overall pathogen clearance. The order in which antibiotics and phage are applied may also have a significant impact. Because 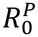 increases with initial pathogen biomass, reducing bacterial density with antibiotics before phage administration can weaken phage amplification and produce a shallower phage-driven crash. Phage-first treatment may therefore preserve the amplification needed for a deep crash, although the optimal sequence will depend on antibiotic efficacy and resistance dynamics. Indeed, an effective antibiotic treatment may render subsequent phage amplification ineffective. Simultaneous deployment of antibiotic and phages may also be suboptimal, particularly for bacteriostatic antibiotics. Note, however, that lowering biomass is not detrimental to phage amplification in the same way in the case of passive 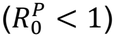 phage therapy, as in this case the phage is essentially acting as a second antibiotic (**Methods**). From our analysis of batch growth, we find that bacterial growth rate is a key determinant of efficacy, indicating that growth-inhibiting antibiotics may interfere with phage activity during the limited window of growth-favorable conditions. Conversely, reducing pathogen biomass may lower the supply of resistance mutations, creating a potential trade-off between maximizing phage amplification and limiting resistance emergence.

We find a counterintuitive relationship between the presence of bacterial competitors and phage therapy efficacy. It has been suggested that the presence of a competitor may enhance phage therapy, with the competitor exerting additional ecological pressure on the target pathogen.^18,48^ It is indeed the case that a sufficiently strong competitor can improve the efficacy of bacterial elimination, but this is not a universal outcome. We find that in both chemostat and batch growth, there are regimes in which a competitor can significantly worsen the efficacy of phage therapy, even eliminating the population crash altogether. This outcome arises from the dependence of phage therapy on bacterial biomass and growth rate. While a competitor can exert ecological pressure, this can interfere with phage replication, leading to less overall lysis. The mechanism depends on the resource environment: under continuous nutrient supply, competition can suppress pathogen recovery after a crash, whereas in batch growth, nutrient depletion can suppress the bacterial growth required for productive phage infection. Given the variability across bacterial infections and phages, the effects of introducing competitors should be evaluated in the relevant ecological context, as even a competitor that is beneficial on average can have negative impacts in some conditions.

While our model captures the transient crashes seen *in vitro*, our representation of phage therapy is simplified. For example, we model infection as an instantaneous mass-action reaction in which adsorption immediately leads to lysis and progeny, but phage infection is in reality a time-delayed, multistep process.^49^ The phage lifecycle also depends strongly on host physiology, impacting factors such as latent period and burst size.^44–46^ Since the pathogen population crash emerges from phage self-amplification, we expect it will persist in more realistic models as well. However, more realistic infection dynamics could alter quantitative predictions. Indeed, we show in our analysis of batch growth that growth-dependent lysis can alter elimination dynamics. Other features, such as infection delays, could alter the maximum depth of the crash and the timing of resistance. Beyond infection dynamics, more realistic representations of phage clearance may also alter quantitative predictions since the phage elimination rate appears in the denominator of 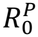. For example, a recent pharmacokinetic study showed that phage clearance in mammals can follow second-order kinetics,^47^ rather than the first-order kinetics used here. Another study found that repeated phage dosing accelerated phage clearance,^50^ which may reduce 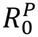 substantially. Thus, while our framework is useful for identifying general principles, it is likely that phage therapy models used for clinical application will benefit from a more detailed representation of the specific phage-host pair.

These analyses consider only a single phage, while phage therapy approaches often rely on cocktails of phages.^6,51^ Full characterization of the transient dynamics driven by cocktails requires further study, but our current results suggest several hypotheses. For example, if one phage in the cocktail has a significantly higher 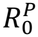 than the others, it may dominate the initial dynamics, allowing the cocktail’s early effects to be approximated by those of the fastest-amplifying phage. Alternatively, if all phages have similar 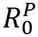, the initial performance of the cocktail might be approximated by an effective single-phage model, depending on how the phages compete for susceptible hosts.

However, these approximations would not extend to the evolution of resistance, as simultaneous resistance to multiple phages may require multiple independent mutations and therefore arise much less frequently than resistance to a single phage. Similarly, we show that more rapid lysis leads to earlier expansion of resistant populations (**Fig. 3d**). Thus, a phage with lower 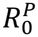 may be of unexpected importance if resistance to more rapidly amplifying phages emerges or expands rapidly.

Although long-term steady states of standard phage therapy models are insufficient to predict pathogen elimination, long-term analysis of phage therapy remains critical. Clinically, multiple doses or multiple phages are generally required to achieve clearance.^5^ These longer timescales are particularly relevant for the treatment of chronic infections, such as those found in cystic fibrosis.^52^ Thus, to maximize predictive power, it would be worthwhile to expand our models to consider the ecological and evolutionary conditions of the pathogen population after multiple rounds of dosing. Iterative application of our framework is a possible approach, as the short-term dynamics after each dose may follow principles similar to those we outline. Such analyses could be used to estimate the optimal timing for addition of new phages or antibiotics.

Just as simple, analytically tractable models form the foundation of classical pharmacology, we hope that our framework will provide a foundation for developing more complex and clinically applicable models of phage therapy. Much as parameters such as clearance and target binding affinity remain important in highly detailed physiologically-based pharmacokinetic models,^53^ we anticipate that the phage and pathogen reproductive numbers will remain useful predictors in more complex phage therapy models. By identifying the competing processes of phage amplification, bacterial depletion, and ecological recovery, our framework provides a basis for predicting when phage therapy can eliminate an established bacterial population rather than merely suppress it.

## Acknowledgements

This work was supported by NIH grants R35GM146949 (to B.H.G.), DP1 DK147449 (to K.C.H.), and U01 DE035635 (to K.C.H. and B.H.G.), Human Frontier Science Program grant RGEC33/2023 (to B.H.G.), and a Stanford Bio-X Fellowship (to J.A.L.).

## Author contributions

Conceptualization: J.A.L., K.C.H., B.H.G.; Methodology: J.A.L., B.H.G.; Investigation: J.A.L., B.R., K.C.H., B.H.G.; Analysis: J.A.L., K.C.H., B.H.G.; Writing-Original Draft: J.A.L., K.C.H., B.H.G.; Writing-Review and editing: all; Supervision: K.C.H. and B.H.G.; Funding Acquisition: J.A.L., B.H.G., K.C.H.

## Data and code availability

All original code has been deposited on GitHub and is publicly available at https://github.com/jamie-alc-lopez/phage_PKPD as of the date of publication. This study generated no new experimental data.

## Methods

### Model simulation

To accurately simulate the low population densities occurring during phage-driven crashes, we integrate the model equations in logarithmic space. For each state variable *x*, we transform its governing equation according to 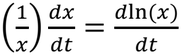, and numerically integrate the resulting system using MATLAB’s ode15s solver. For chemostat invasions, the system is first allowed to reach its phage-free steady state before phage introduction. Crash fold change is defined as the first local minimum of the pathogen density divided by its pre-treatment steady-state density.

### Model parameterization

While our qualitative findings are not restricted to a single parameterization, we have chosen baseline parameters that approximately reflect the dynamics of *Escherichia coli* and its lytic phages. Baseline parameter values are listed in **Table 1**. For simplicity, we assume a system volume of 1 mL, so that densities below 1 CFU/mL correspond to fewer than one viable bacterial cell in the modeled volume and are treated as crossing an extinction threshold. Values of the dilution rates and nutrient supply rate *S* can vary substantially among different environments, so we adopt values from chemostat experiments that also provide an estimate of one of our bacterial growth parameters.^54^ For phage parameters, we select *β* and *k*_ads_ near the midpoints of the ranges reported in Blazanin et al.^55^

**Table 1:** Baseline parameters used in the bacteria–phage model.

| **Parameter** | **Description** | **Value** | **Units** | **Source** |
|---|---|---|---|---|
| *K* | Monod half-saturation constant | 0.073 | mg nutrient L<sup>-1</sup> | <sup>56</sup> |
| *μ* | Maximum nutrient uptake coefficient | 4.42 × 10<sup>-6</sup> | (mg nutrient L<sup>-1</sup>) (CFU mL<sup>-1</sup>)<sup>-1</sup> h<sup>-1</sup> | <sup>57</sup> |
| *Y* | Biomass yield on nutrient | 4.2 × 10<sup>5</sup> | (CFU mL<sup>-1</sup>) (mg nutrient L<sup>-1</sup>)<sup>-1</sup> | <sup>54</sup> |
| *β* | Phage burst size | 100 | PFUs per lysed cell | <sup>55</sup> |
| *d<sub>N</sub>*, *d<sub>B</sub>*, *d<sub>P</sub>* | Nutrient, bacterial, and phage dilution rates | 0.3 | h<sup>-1</sup> | <sup>54</sup> |
| *k*<sub>ads</sub> | Phage adsorption coefficient | 1.8 × 10<sup>-9</sup> | mL CFU<sup>-1</sup> h<sup>-1</sup> | <sup>55</sup> |
| *S* | Nutrient supply rate | 30 | mg nutrient L<sup>-1</sup> h<sup>-1</sup> | <sup>54</sup> |

For the community simulations in **Fig. 4**, the vector of uptake coefficients for the pathogen is 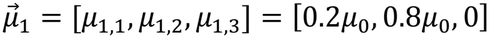 and the vector for the competitor is 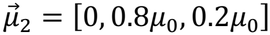, where *µ*_0_ is the growth constant listed in **Table 1**. The target pathogen’s private nutrient niche is small relative to the shared niche: *S*_1_ = 0.75 mg/(L · h), and *S*_2_ = 7.5 mg/(L · h). For this simulation, *d*_*B*_ = *d*_*N*_ = 0.15 h^−1^, *k*_ads_ = 2.7 × 10^−9^ mL/(CFU · h), and *P*_0_ = 10^8^ PFU mL^−1^. All other parameters are the same as in **Table 1**.

### Phage-resistant strain model

To model resistance, we add a resistant strain with density *B*_*r*_ that consumes the same nutrient as the sensitive strain. Its maximum nutrient uptake rate is (1 + *s*)*µ*, where *s* is the relative fitness effect associated with resistance. Its phage adsorption constant is (1 + *f*_*r*_)*k*_ads_, where *f*_*r*_ specifies the relative change in phage susceptibility, such that *f*_*r*_ = −1 corresponds to complete resistance and *f*_*r*_ = 0 corresponds to unchanged susceptibility. Phages infecting the resistant strain produce bursts of the same size, *β*, whenever infection occurs, and all other parameters of the resistant strain are identical to those of the sensitive strain. The full model is therefore

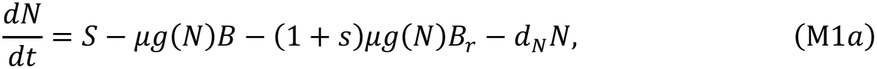

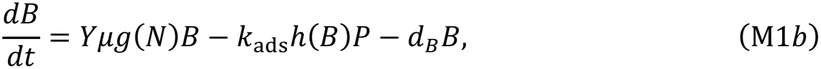

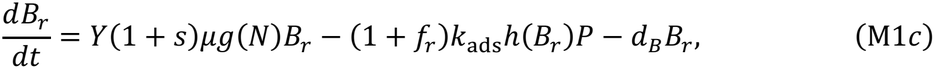

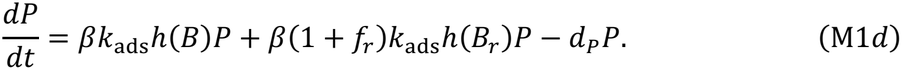

### Community model

The community model contains the phage-sensitive pathogen, *B*_1_, a phage-insensitive competitor, *B*_2_, and three nutrients, *N*_1_, *N*_2_, and *N*_3_. *N*_1_ is consumed only by the pathogen, *N*_3_ only by the competitor, and *N*_2_ by both. Each nutrient *j* is supplied at rate *S*_*j*_ and removed at rate *d*_*N,j*_. Microbe *i* consumes nutrient *j* at rate *µ*_*i,j*_*g*_*i,j*_(*N*_*j*_)*B*_*i*_, with the corresponding contribution to bacterial growth determined by the yield coefficient *Y*_*i,j*_. Each microbe is removed at rate *d*_*B,i*_. Each growth function *g*_*i,j*_ takes the Monod form of Eq. 4, with a potentially distinct half-saturation constant *K*_*i,j*_. The phage infects only the pathogen. The full model is

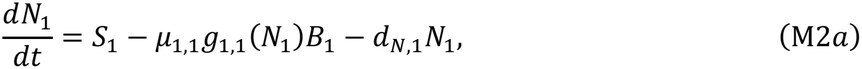

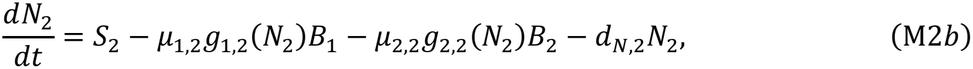

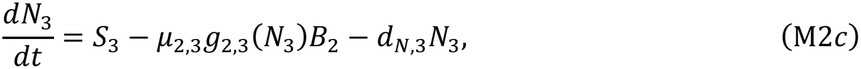

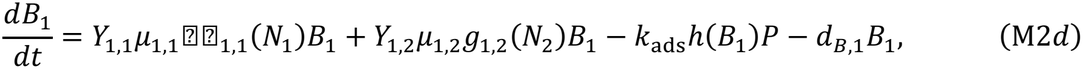

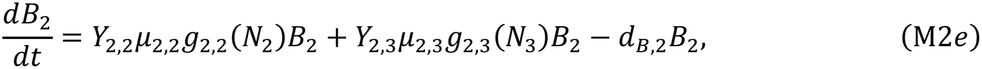

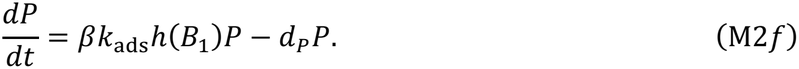

### Batch model

The batch model (**Fig. 5**) is obtained from the chemostat models by setting the nutrient supply and all dilution rates to zero. Each simulation consists of a single batch of duration *t*_*f*_ = 48 h, which begins with a nutrient bolus, *N*_*B*_, an initial pathogen density, *B*_0_ = 10^7^ CFU/mL, and phage at an MOI of 10. Because the nutrient concentration can fall to near zero during a batch, we use a growth-dependent lysis function, *h*(*B, N*), in which mass-action lysis is scaled by a saturating function of the bacterial growth rate with half-saturation constant *K*_*g*_ = 0.5 h^−1^. This formulation suppresses phage-mediated lysis as bacterial growth approaches zero. The monoculture batch model (**Fig. 5b,c**) is therefore

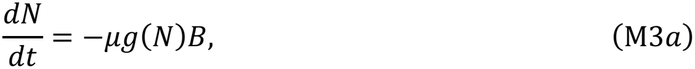

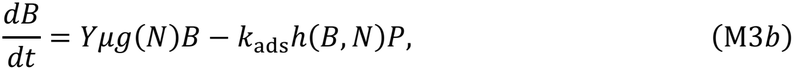

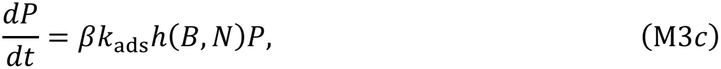

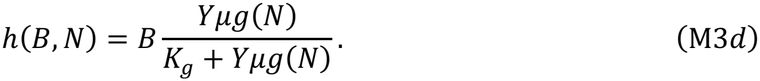

Because the batch model has no dilution, 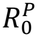 and 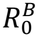 cannot be defined as in the chemostat. We instead characterize the monoculture batch by an analogue of the reproductive ratio evaluated at the start of the batch, 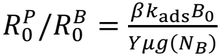, which takes the same form as the chemostat ratio when *d*_*B*_ = *d*_*P*_, although growth-dependent lysis modifies the actual initial phage amplification rate. Crash fold change is measured as the minimum pathogen density reached during the batch divided by *B*_0_, such that a fold change of 1 indicates that the pathogen never fell below its initial density. For the community version of the model, the growth-dependent lysis function uses the sum of the pathogen’s growth contributions from both nutrients.

### Phage therapy efficacy when 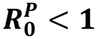

Our results center on self-amplifying phage therapy 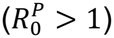, which distinguishes phage treatment from conventional antibiotic dosing. However, if 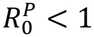, there exists a regime in which 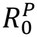 is only partially predictive of crash magnitude. This regime is referred to as “passive” phage therapy and has been analyzed extensively by Payne and Jansen.^34^ We include a brief analysis of passive phage therapy here for completeness.

When 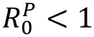 and the initial phage-mediated lysis rate is small relative to phage dilution 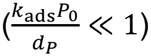, treatment is ineffective because phages cannot amplify sufficiently to compensate for their loss, and the initial dose is too small to substantially deplete the bacterial population. However, if 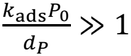, the pathogen can be substantially reduced even without net phage amplification, and the crash minimum will therefore not be determined by 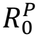 alone.

For example, in the limiting case of negligible phage production, with bacterial growth during treatment being balanced by dilution (i.e., *g*(*N*) ≈ 1 at the pre-phage steady state), the crash minimum approximately scales as log 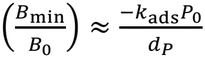. This reflects the cumulative exposure to an initially administered phage population that decays at rate *d*_*P*_. This expression resembles 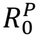 in its dependence on adsorption and phage loss but depends on the initial phage density rather than the initial bacterial density and does not include burst size. Thus, crashes during passive phage therapy can also feature an exponential sensitivity to phage adsorption and phage dilution, despite their different dependence on initial population densities and the absence of net phage amplification.

### Analytical approximations of the first phage-driven population crash

In the following sections, we derive analytical approximations for the minimum pathogen population reached during the first phage-driven collapse. The core approach of these derivations is to divide the early stage of phage therapy into multiple phases, each of which can be approximated by a reduced, analytically tractable model. These reduced models are then matched at the transitions between phases to estimate the complete crash dynamics.

We consider two limiting forms of the pathogen growth response function: 1) a linear response to nutrient abundance, corresponding to a strongly unsaturated growth function, and 2) a constant growth rate, corresponding to a strongly saturated growth function. For each case, we derive two approximations. The first retains more of the underlying dynamics and is used for quantitative comparison with numerical simulations. The second sacrifices some accuracy for interpretability, expressing the dominant scaling behavior in terms of reproductive numbers.

### Approximation for crash with linear pathogen growth response

We now consider the case of a linear pathogen growth response during the crash. We refer to the first phase of the crash phase Ia. In this phase, the phage dynamics are dominated by phage production through lysis, while the bacterial dynamics are dominated by phage predation. Nutrient concentrations are approximated as constant. In this approximation, we also neglect the effect of dilution on nutrient levels (consistent with robust pathogen colonization, 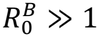) and assume linear growth and infection kinetics, *g*(*N*) = *N*/*K* and *h*(*B*) = *B*. For brevity, we absorb the factor 1/*K* into *µ* throughout this section. The reduced dynamics are therefore

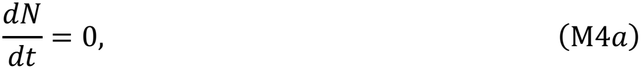

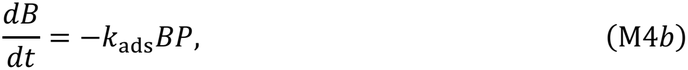

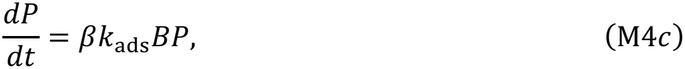

with initial conditions *N*(*t* = 0) = *N*^*^ = *d*_*B*_/*Yµ, B*(*t* = 0) = *B*_0_ = *YS*/*d*_*B*_, and *P*(*t* = 0) = *P*_0_, corresponding to the pre-phage steady state. This system can be solved analytically, yielding

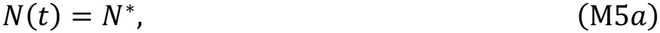

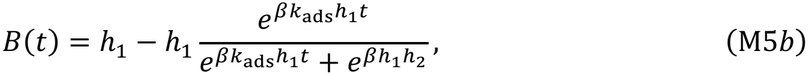

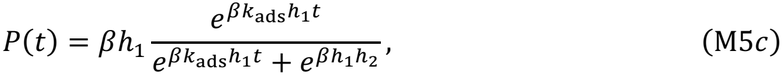

where *h*_*i*_ are integration constants:

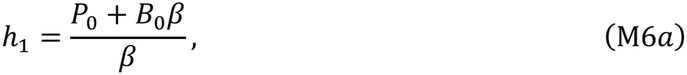

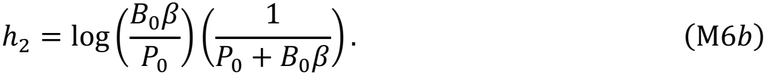

Phase Ia ends once nutrient accumulation becomes appreciable. We approximate this as the point where nutrient consumption falls to half the supply rate, *S* − *µBN*^*^ = *µBN*^*^, giving us a critical microbial density of 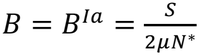, equivalent to *B*_0_/2. Solving yields

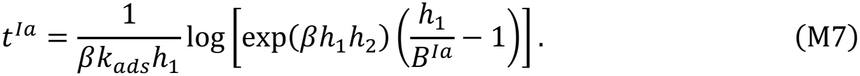

After *t*^*Ia*^, the system moves into phase Ib. In this phase, the phage dynamics are still dominated by lytic particle production, and the bacterial dynamics are still dominated by phage predation. The nutrient dynamics, however, are now dominated by external supply. In this approximation, we once again neglect the effect of dilution on nutrient levels. The reduced dynamics are therefore

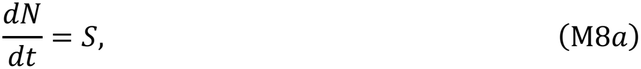

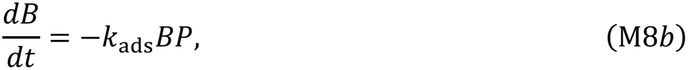

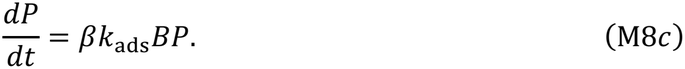

The phage and bacterial dynamics of this phase are the same as in phase Ia. The nutrient dynamics are

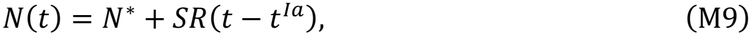

where *R*(·) is the ramp function. To determine when phase Ib ends, we identify the bacterial density at which phage production would balance phage dilution in the full model, *Bβk*_ads_ = *d*_*P*_. This occurs at 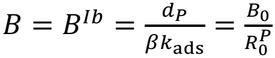. Substituting this threshold into the phase I *B*(*t*) solution and solving yields

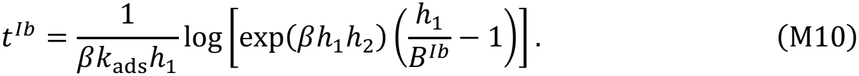

Since we have neglected phage and bacterial dilution in phase I, we can determine the phage density at the end of phase Ib using conservation of *P* + *βB*. Thus, the initial conditions for phase II are

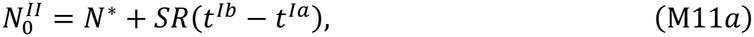

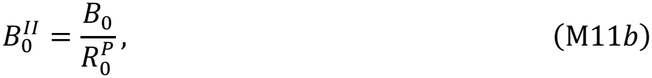

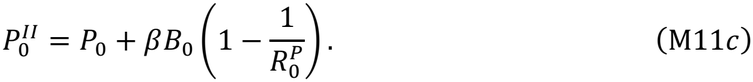

After the end of phase I, bacterial growth and dilution become significant. In phase II, nutrient dynamics are dominated by supply, bacterial dynamics are controlled by growth, phage predation, and dilution, and phage dynamics are dominated by dilution:

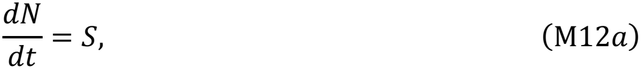

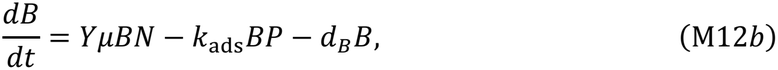

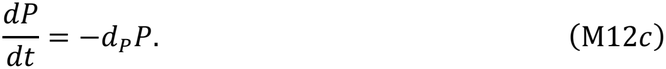

We reset the time origin to the beginning of phase II, so that *t*^*Ib*^ corresponds to *t* = 0 in this system. Given the initial conditions from the end of phase Ib, we can solve this system exactly:

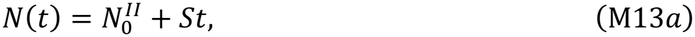

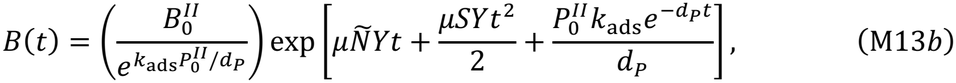

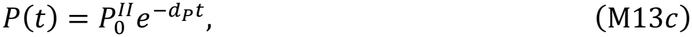

where 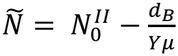
To determine the minimum bacterial population size, we find the time at which the derivative of the exponent in Eq. M13b vanishes

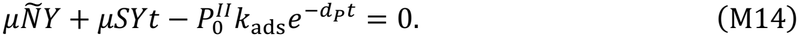

Solving for the crash time gives

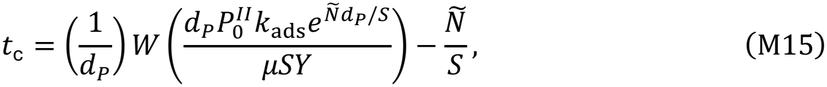

where *W* is the product log function. Substituting this into Eq. M13b provides the minimum bacterial abundance.

This minimum abundance takes a simple form when (1) little nutrient accumulates before phase II, (2) the initial phage inoculum is small relative to phage production during phase I, (3) little phage decay occurs before the bacterial population reaches its minimum. If little nutrient accumulates, we have that *Ñ* ≈ 0, which simplifies the crash time to

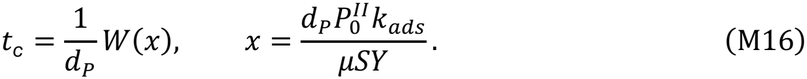

Equivalently, 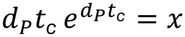 by the definition of the product log function. Eq. M13b can be rearranged into

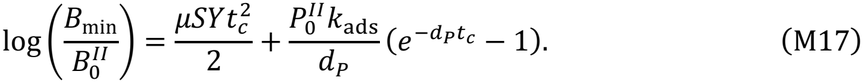

At *t*_*c*_, the minimum condition (Eq. M14 with Ñ ≈ 0) gives 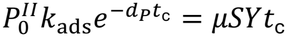. Substituting into Eq. M17 yields

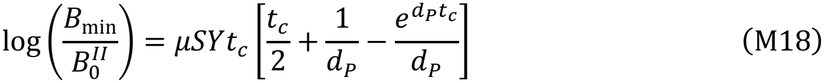

and rewriting in terms of the product log function yields

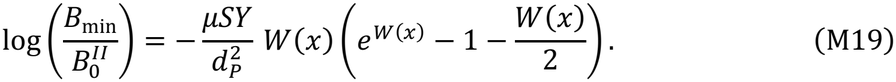

For a small initial phage inoculum and 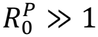, nearly all the lysed bacterial biomass is converted to phage, so 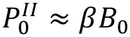 and 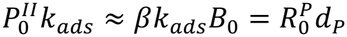. Together with *Yµ* = *d*_*B*_/*N*^*^, this gives

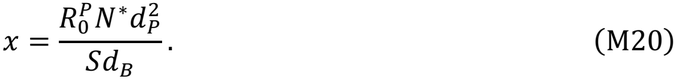

If phage decay is minimal before the bacterial minimum, we have *d*_*P*_*t*_*c*_ = *W*(*x*) ≪ 1. In this regime, *W*(*x*) ≈ *x*, so the crash time is

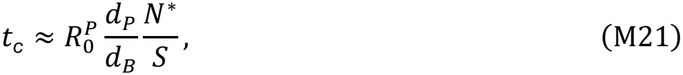

We can then substitute the Taylor expansion *W*(*x*)(*e*^*W(x)*^ − 1 − *W*(*x*)/2) = *x*^2^/2 + *O*(*x*^3^) into Eq. M19,

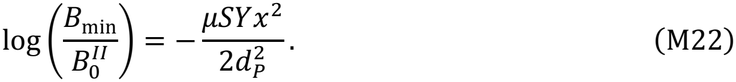

As 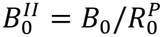, this simplifies to

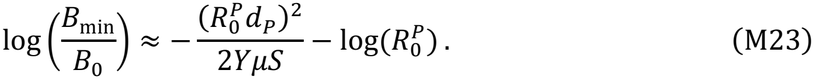

### Approximation for crash with constant pathogen growth rate

In a culture with strong growth saturation, the growth rate will not continue to rise as the focal bacterial population is decreased by phage predation, provided that nutrient availability remains sufficiently high and *K* is sufficiently small to maintain saturated growth throughout the crash (i.e., *g*(*N*) ≈ 1 is rapidly achieved after phage addition).

This lack of growth response could also arise from the presence of a competitor that consumes excess nutrients, thereby limiting nutrient accumulation and changes in pathogen growth rate.

Phase I in this limit is similar to that of the linear growth dynamics, as the phage and bacterial dynamics are largely independent of bacterial growth. The primary difference is that we can neglect nutrient dynamics, as *N* has no impact on pathogen dynamics under the constant-growth approximation. This gives the following initial conditions for phase II:

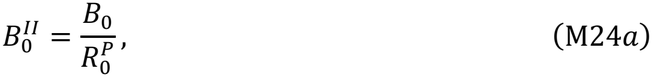

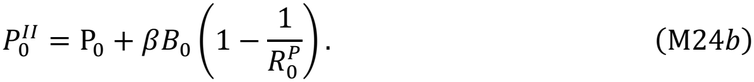

In phase II of this limit, we neglect the nutrient dynamics and assume bacterial growth is always at its maximum:

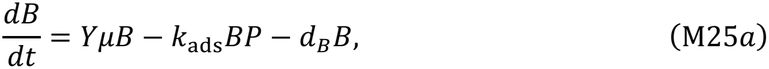

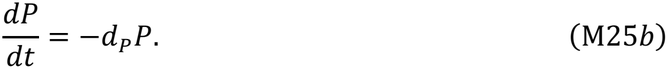

This system can be solved to yield

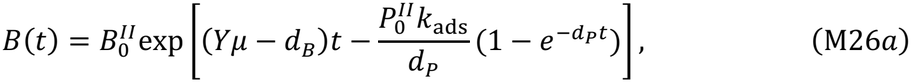

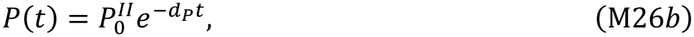

We can solve for the collapse time by setting the derivative of the argument of the exponential function to zero:

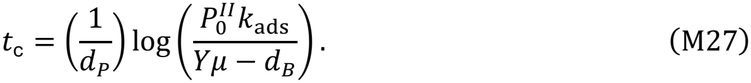

A positive crash time requires 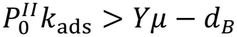, so that phage-mediated killing initially exceeds net bacterial growth. Substituting into *B*(*t*) yields

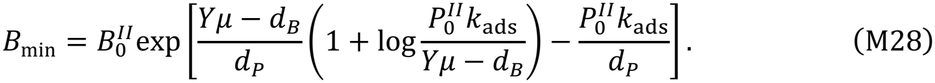

This result can be written in terms of the reproductive numbers 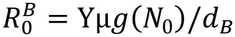 and 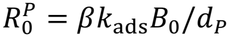. With strong saturation, *g*(*N*_0_) ≈ 1, so

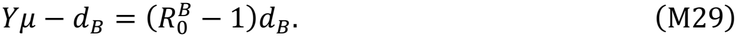

During the initial lysis phase, the bacteria are reduced to 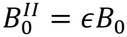, where 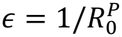 (Eq. M24a), and the lysed biomass is converted to phage, so 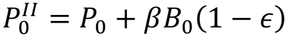. For a small inoculum and nearly complete conversion 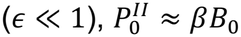, and

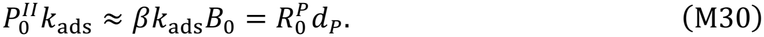

The crash time is then

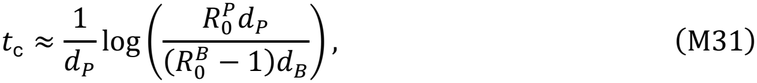

which is positive when 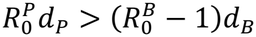, and the minimum bacterial density satisfies

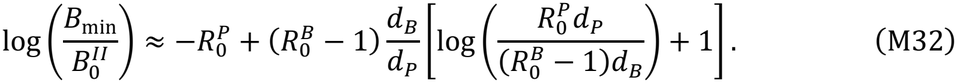

Neglecting the initial *ϵ*-fold decrease in *B* during the lysis phase 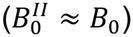, the resulting approximation for the total crash fold change is

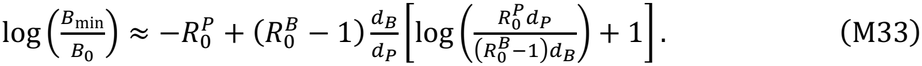

